# Biochemical characterization of *Wuchereria bancrofti* vaccinia-related kinase identifies chemical starting points with antiparasitic activity against filarial parasites

**DOI:** 10.64898/2026.12.08.772196

**Authors:** Abdulhakeem O. Sulyman, Magdalena Ruiz Perez, Frederick A. Partridge, Andrew Steven, Parul Sharma, Shrilakshmi Hegde, Joseph Turner, Alastair J. Barr

## Abstract

Filarial nematodes are responsible for debilitating neglected tropical diseases, including lymphatic filariasis, and there is a need for new therapeutic targets and macrofilaricidal agents. Vaccinia-related kinase (VRK) is a serine/threonine protein kinase with essential roles in nematode development, reproduction and survival, but its potential as a therapeutic target in filarial parasites has not been explored. Here, we biochemically characterized VRK from *Wuchereria bancrofti* (Wb-VRK), and identified small-molecule inhibitors that inhibit Wb-VRK and have activity against the closely related human filarial pathogen, *Brugia malayi,* in a phenotypic assay. Recombinant Wb-VRK was expressed, purified and demonstrated ATP-dependent kinase activity, with an apparent ATP K_m_ of 84 µM. Screening of the opnMe kinase compound collection using differential scanning fluorimetry identified Wb-VRK binders, three of which produced thermal shifts greater than 2.5 °C. Subsequent biochemical analysis identified BI-605906, BI-4732 and BI-8128 as concentration-dependent inhibitors of Wb-VRK, with IC_50_ values of 4.0, 1.8 and 1.6 µM, respectively. BI-605906 preferentially inhibited Wb-VRK over human VRK1, whereas BI-4732 and BI-8128 inhibited both kinases. ATP competition experiments supported an ATP-competitive mechanism of inhibition. All three compounds with Wb-VRK inhibitory activity in biochemical assays were also active against *B. malayi* microfilariae, in both a motility and 3-(4,5-dimethylthiazol-2-yl)-2,5-diphenyltetrazolium bromide (MTT) assay, a measure of metabolic activity, which is a proxy for viability. The potency in the phenotypic assay tracked biochemical activity suggesting an ‘on-target’ effect via VRK. Molecular docking predicted binding within the ATP-binding cleft and identified differences in the predicted interactions of BI-605906 with the parasite and human kinase that may contribute to its selectivity. These findings establish Wb-VRK as a tractable biochemical target and identify chemical starting points with preliminary antiparasitic activity, providing a basis for further investigation and development of filarial kinase inhibitors.

## 1. Introduction

Lymphatic filariasis (LF) is a mosquito-borne neglected tropical disease caused by the filarial nematodes *Wuchereria bancrofti* (90% of cases), *Brugia malayi* and *Brugia timori*. These filarial worms grow and reproduce within the human lymphatic system and intralymphatic infection triggers chronic lymphatic pathology leading to lymphoedema, elephantiasis and hydrocele [1,2]. Despite substantial progress via the Global Programme to Eliminate Lymphatic Filariasis (GPELF), lymphatic filariasis remains a major global health problem. In 2023, 657 million people in 38 countries, mainly in South-East Asia and Africa, required preventive chemotherapy for LF, and the latest (2018) World Health Organization (WHO) estimate of the number of infected individuals is 51 million [3].

Current elimination strategies rely heavily on repeated mass drug administration using albendazole in combination with either diethylcarbamazine, ivermectin or both (triple therapy), which temporarily clears circulating microfilariae to reduce transmission, but has limited activity against adult worms. Given that adult filariae have a minimum reproductive life-span of >5 years, elimination requires sustained suppression of transmission over multiple treatment rounds [4–7].

The development of safe and effective macrofilaricidal agents capable of selectively killing adult worms therefore represents a major unmet need in LF drug development that has the potential to accelerate disease elimination as a public health problem. In addition, such agents may help reduce the risk of chronic progressive lymphatic pathology. Doxycycline is established as a safe macrofilaricide for LF via targeting of the filarial symbiont *Wolbachia*, but contraindications in children and pregnancy, as well as long-treatment courses limit scalable rollout, other than for case management and in selected use cases [8]. The WHO has therefore identified short-course macrofilaricide development as a high-priority research objective [9]. Such treatments could also have broader applications against other medically and veterinary important filarial parasites, including *Onchocerca volvulus*, the causative agent of river blindness, for which existing treatments have limited activity against adult worms [6].

Protein kinases are recognised as one of the most important families of drug targets due to their fundamental role in regulating cellular biology and their druggability. Currently there are nearly 100 FDA-approved small molecule inhibitors [10], predominantly for oncology and inflammatory diseases. However, the application of kinase-targeted therapeutics to parasitic infectious diseases remains comparatively underdeveloped despite considerable potential [11–14].

Vaccinia-related kinases (VRKs) are an evolutionarily conserved family of protein kinases found throughout Metazoans. Whereas many invertebrate species, such as *C. elegans* and *W. bancrofti*, possess a single VRK orthologue, vertebrates have three VRK paralogues (VRK1–3). Analysis of publicly available *B. malayi* RNA-seq data shows that the VRK orthologue Bm3664 is expressed across the life cycle, including in adult females, with relatively higher expression in germline tissue and early larval stages and lower expression in the adult female head [15]. In humans VRK1 and VRK2 are serine/threonine kinases, whereas VRK3 is a pseudokinase. The VRK family is of particular interest because VRK1 has emerged as a therapeutic target for various cancers, whereas parasite VRK is recognised as a potential anti-parasitic drug target, as discussed below. Human VRKs are involved in diverse cellular processes, including cell-cycle progression, chromatin regulation and responses to DNA damage via substrates including transcription factors, p53, Barrier to Autointegration Factor (BAF-1) and histone H37 [16–19]. Structurally, VRKs have the canonical kinase fold and possess a unique helix (αC4) between αC and β4 [20].

Studies in *C. elegans* have established VRK1 as an important regulator of cell division, development, reproduction and cellular homeostasis that is expressed at all life-stages. During embryonic mitosis, VRK1 phosphorylates BAF-1 and is required for its appropriate localisation, thereby contributing to nuclear-envelope assembly and normal mitotic progression [21]. Genetic studies using a *vrk-1* mutant have demonstrated broader developmental requirements for VRK1, including formation of the vulva, uterus and somatic gonad, regulation of anchor-cell polarity and invasion, and appropriate EGL-17/FGF signalling, resulting in sterility [22]. VRK1 is also required for normal germ-cell proliferation and acts through regulation of the p53-like protein CEP-1, linking VRK1 activity to cell-cycle control and germline development [23]. More recently, VRK1 has been shown to promote longevity through direct phosphorylation and activation of AMP-activated protein kinase (AMPK), demonstrating a role in post-mitotic somatic cells and cellular energy homeostasis [24]. Recent work has demonstrated a role for VRK1 in meiosis; depletion of VRK1 delayed chromosome pairing, caused chromosome abnormalities and increased oocyte apoptosis, indicating a role of the VRK1 pathway in maintenance of genome integrity during gametogenesis [25].

Collectively, these studies establish the single *C. elegans* VRK orthologue as a kinase that is functionally important for multiple processes highlighting VRK as a potential biological vulnerability in nematodes. Whether these VRK functions are conserved between the free-living nematode *C. elegans* and parasitic nematodes such as *W. bancrofti* remains unclear. The challenging nature of robust reverse-genetic approaches in filarial parasites, particularly *W. bancrofti* [26], creates a need for complementary approaches to target validation. Consequently, the development of a small-molecule inhibitor to perturb VRK activity would offer an important complementary strategy for interrogating gene function in filarial parasites (Figure 1A).

**Fig 1.**
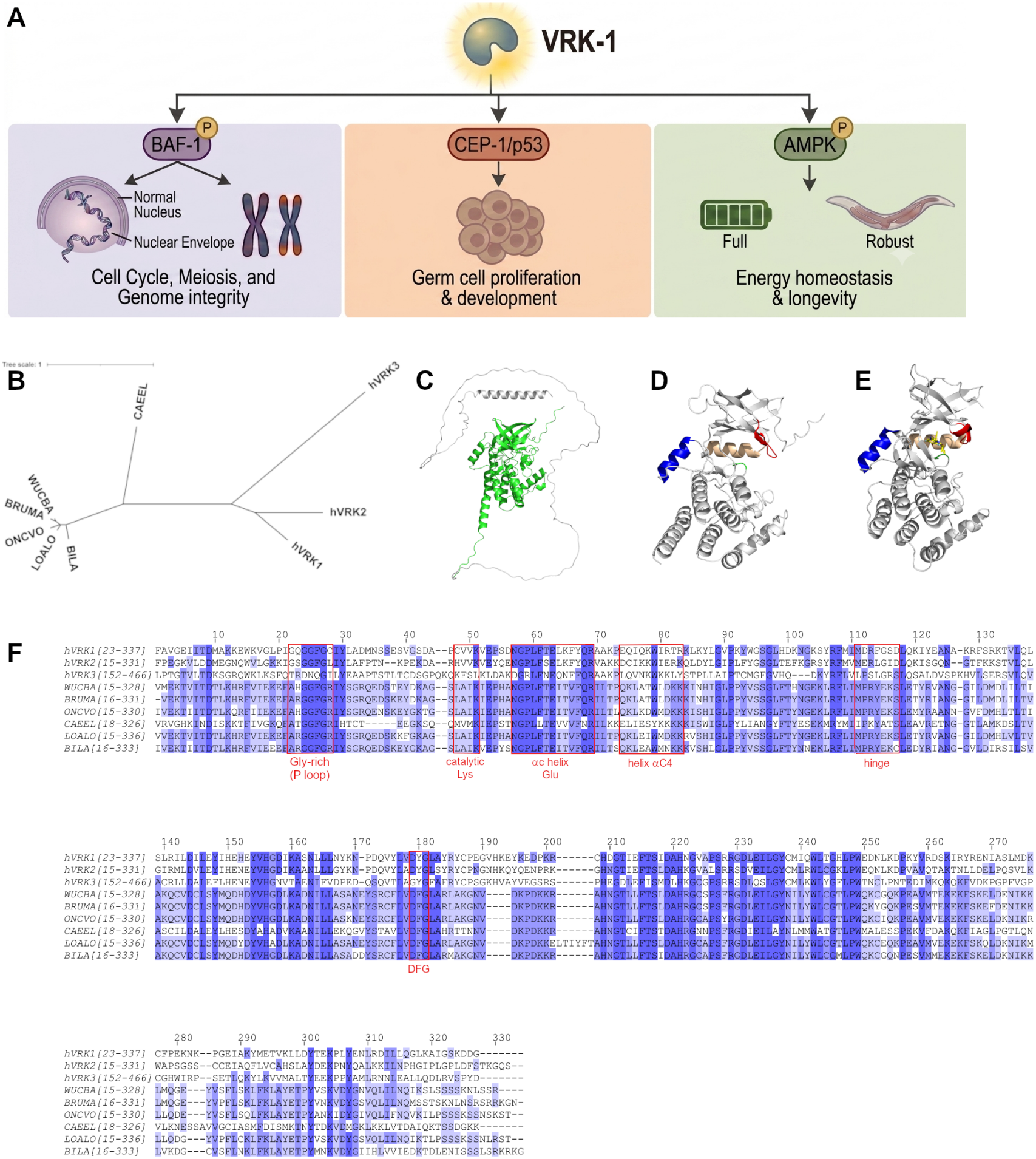
*W. bancrofti* VRK as a therapeutic target. (A) Schematic summarising biological processes and cellular pathways associated with VRK in *C. elegans* that have been revealed through genetic and functional studies. These studies demonstrate that VRK1 regulates multiple essential biological processes in nematodes and provide a rationale for investigating VRK as a therapeutic target in filarial parasites.. (B) Maximum-likelihood phylogenetic tree of VRK kinase domain sequences: human (hVRK1, hVRK2, hVRK3), *C. elegans* (CAEEL), *S. digitata* (BILA), *O. volvulus* (ONCVO), *L. loa* (LOALO). *B. malayi* (BRUMA) and *W. bancrofti* (WUCBA). Amino acid sequences were aligned using Clustal Omega, and the phylogeny was inferred using the maximum-likelihood method in MEGA12 with the LG substitution model. (C) AlphaFold2 (AF-J9FK31-F1-model_v4) structural prediction of *W. bancrofti* VRK with residues 1-339 coloured green. (D) Key predicted structural features of *W. bancrofti* VRK: αC4-helix (blue), αC helix (wheat), glycine-rich P-loop (red) and DFG motif (green), with inhibitor-bound human VRK1 (pdb: 6VXU) for comparison (E). (F) Multiple sequence alignment of VRK proteins. Amino acid sequences were aligned using Clustal Omega and visualised in Jalview. Conserved residues are shaded according to sequence conservation, with darker shading indicating higher conservation. Conserved kinase motifs are indicated.

In this study, we sought to identify and characterise small-molecule inhibitors of *Wuchereria bancrofti* VRK (Wb-VRK) as pharmacological tools for investigating VRK function in filarial nematodes. We used recombinant protein expression to purify the kinase, differential scanning fluorimetry (DSF) to identify compounds capable of binding and stabilising Wb-VRK, and biochemical kinase assays to assess inhibition of catalytic activity. Kinase inhibitors from the opnMe compound collection and known human VRK inhibitors, VRK-IN-1 and BI-D1870 [20,27], were tested against *B. malayi* microfilariae, the experimentally testable filarial species used for parasite antifilarial studies. Molecular docking was subsequently used to investigate the structural basis of inhibitor binding. Together, these approaches establish a workflow for the discovery and pharmacological interrogation of Wb-VRK inhibitors and provide a foundation for assessing VRK as a potential therapeutic target in lymphatic filariasis.

## 2. Materials and Methods

### 2.1 Sources of test compounds

The inhibitors, VRK-IN-1 and BI-D1870 were purchased from Sigma-Aldrich and MedChemExpress respectively. All other compounds were kindly provided by Boehringer Ingelheim via its open innovation platform opnMe, available at https://www.opnme.com. All compounds were dissolved in 100% DMSO at 10 mM.

### 2.2 Purification of VRK enzymes

A human VRK1 kinase domain (amino acids 3-364) expression construct, tagged with an N-terminal 10xHis tag TEV sequence[28], was sourced from Addgene (#79684). The *W. bancrofti* VRK kinase domain sequence (amino acids 1-339 and 12-331, Appendix S1-S2) was synthesised (Genscript) with codon optimisation for *E. coli* expression and sub-cloned into the *NdeI* and *XhoI* sites of pET-24a carrying the C-terminal 6xHis tag. Expression was performed in *E. coli* BL21(DE3) cells expressing lambda phosphatase (Addgene plasmid #79748) with spectinomycin (100 μg/ml) and either kanamycin (50 μg/ml) or ampicillin (100 μg/ml) grown in LB broth. The cultures were grown at 37 °C with shaking until the OD_600_ reached 0.6-0.8, and then protein expression was induced overnight at 18 °C with 0.5 mM Isopropyl β-D-1-thiogalactopyranoside (IPTG). Cells were centrifuged, and the pellet was resuspended in binding buffer (50 mM HEPES pH 7.5, 500 mM NaCl; 5 mM imidazole; 5% glycerol, 1 mM TCEP) prior to lysis using a Sonics Vibra-Cell probe sonicator. The lysate was centrifuged at 23,000 x *g* for 30 minutes at 4 °C and the supernatant was passed through Ni-NTA resin by gravity flow. Protein was purified following washing of the column with binding buffer containing 30 mM imidazole and eluted in the same buffer containing 250 mM imidazole. Eluted fractions were pooled and concentrated with a 10K centrifugation filter (Amicon) and then further purified by size exclusion chromatography using a HiPrep 16/60 Sephacryl S-300 HR column in 50 mM HEPES pH 7.5, 150 mM NaCl, 1% glycerol and 0.5 mM TCEP on an AKTAprime. Peak fractions were analysed by SDS-PAGE, pooled, concentrated and stored at −80 °C. The identity of the protein was characterised by mass spectrometry (KCL Chemistry Research Facility).

### 2.3 Differential Scanning Fluorimetry (DSF)

Protein thermal shift assays were performed as described previously[29] using a CFX Opus 96 real-time PCR system (Bio-Rad) in hard-shell 96-well PCR plates (HSP#9601) in duplicate. Using a 20 μl assay volume, kinase protein (2 μM) in 10 mM HEPES pH 7.5, 500 mM NaCl and 5× SYPRO Orange dye (ThermoFisher Scientific) were combined with test compounds (10 μM). The assay DMSO concentration was 1% v/v. The melt curve range was 25 – 95 °C with 1 °C increments/min and measurement in the FRET channel. Melt curves were analysed by sigmoid fitting on DSFworld [30] to determine the T_m_.

### 2.4 Kinase assays

Kinase activity was measured using the ADP-Glo™ Kinase Assay (Promega) according to the manufacturer’s protocol. Reactions were performed in white 384-well hibase plates (Greiner #784075) in assay buffer containing 40 mM Tris (pH 7.5), 20 mM MgCl_2_, 0.1 mg/ml BSA. Recombinant VRK was incubated with dephosphorylated α-Casein as a substrate (0.1 μg/ml), ATP (50 μM) and test compounds at the indicated concentrations for 60 min at room temperature. Reactions were terminated by addition of ADP-Glo Reagent followed by Kinase Detection Reagent according to the manufacturer’s instructions. Luminescence was measured using a FLUOstar Omega plate reader (BMG Labtech). Assay conditions were optimised to ensure measurements were performed within the linear range of enzyme activity with respect to enzyme concentration and incubation time. Activity was normalised to DMSO-treated controls and IC_50_ values were determined by nonlinear regression using GraphPad Prism.

### 2.5 Molecular docking

Molecular docking studies were performed using the Schrödinger Maestro suite (Schrödinger, release 2026-4, LLC). Protein structures were prepared using the Protein Preparation Wizard, and ligands were prepared using LigPrep to generate appropriate protonation states at physiological pH. Receptor grids were generated around the ATP-binding site and docking was performed using Glide in Standard Precision (SP) or Extra Precision (XP) mode with default parameters. Docking poses were ranked by GlideScore and visually inspected for consistency with known kinase–ligand interactions.

### 2.6 Ethical approval and source of parasites

*Brugia malayi* microfilariae used in this study were obtained from gerbils (*Meriones unguiculatus*) experimentally infected with *B. malayi* that are housed at the biomedical services unit, University of Liverpool. All animal work was carried out in strict accordance with the UK Home Office regulations (Home Office license: PP6173839), with prior approval from Animal Welfare and Ethical Review Body (AWERB) from School of Tropical Medicine (LSTM and University of Liverpool).

2.7 *B. malayi* microfilariae motility assay

Microfilariae were obtained by peritoneal lavage of gerbils (*M. unguiculatus*) harboring a patent infection of *B. malayi* as previously described [31]. Microfilariae were purified and resuspended in complete medium consisting of RPMI (Invitrogen) supplemented with 10% fetal bovine serum (Fisher Scientific), 1% penicillin/streptomycin, and 1% amphotericin B (Life Technologies). Microfilariae were plated at a density of 8,000 microfilariae per well in a 96-well plate (in a final volume of 100 μl per well). Compounds to be tested were diluted in complete medium, and 100 μl was added to the appropriate wells to give a dose-response curve. Five replicates were used for each compound, and each plate contained doxycycline (5 μM) and DMSO controls. The assay plates were incubated at 37°C for 9 days in 5% CO_2_. Microfilarial motility was assessed using a blinded, semi-quantitative scoring system on a scale of 0–4, with 0 representing complete loss of motility and 4 representing normal, unrestricted motility.

### 2.8 MTT assay

The MTT assay was performed on day 9 to assess parasite viability quantitatively. Excess culture medium was removed from wells, and microfilariae were incubated with 0.5 mg/mL MTT (3-(4,5-dimethylthiazol-2-yl)-2,5-diphenyltetrazolium bromide (Merck) in PBS at 37 °C for 90 min. After washing in PBS and centrifugation, microfilariae pellets were incubated in 100% DMSO for 1 h at 37 °C to solubilize the blue formazan product. Samples were read at OD 490 nm on a 96-well plate reader (Infinite^®^ F50, Tecan). Statistical analyses were performed using GraphPad Prism. Differences between treatment groups were assessed using the non-parametric Kruskal–Wallis test, followed by Dunn’s multiple comparisons test to correct for multiple comparisons.

## 3. Results

### 3.1 *W. bancrofti* VRK is a conserved kinase suitable for inhibitor discovery

To investigate the suitability of VRK from the filarial nematode *W. bancrofti* as a target for inhibitor discovery, we first assessed sequence conservation and structural features associated with catalytic features. Sequence analysis demonstrated that the kinase domain is highly conserved among filarial nematodes and retains the canonical motifs required for ATP binding and phospho-transfer, suggesting that the enzyme is likely to be catalytically active (Figure 1). Consistent with other members of the VRK family, the Wb-VRK contains the characteristic αC4 helix. An AlphaFold-predicted structural model of Wb-VRK revealed the conserved bilobed kinase fold, together with additional predicted helical elements within the C-terminal region (Figure 1C). Analysis using DeepTMHMM[32] identified no predicted transmembrane helices, indicating that Wb-VRK is unlikely to contain a membrane-spanning domain. This architecture is consistent with a soluble VRK1 protein rather than VRK2, which possesses a C-terminal transmembrane helix that anchors it to the endoplasmic reticulum and nuclear envelope. Analysis of the Wb-VRK sequence for nuclear localisation signals using cNLS mapper[33] predicted a protein that is exclusively located in the nucleus.

### 3.2 Recombinant *W. bancrofti* VRK (Wb-VRK) is catalytically active

To enable biochemical characterisation of Wb-VRK, two recombinant constructs encompassing the catalytic kinase domain were designed based on structural predictions, for expression in *E. coli*. Expression of recombinant Wb-VRK yielded a phosphorylated protein, as determined by high-performance LC–MS analysis coupled to a Quadrupole Time-of-Flight mass spectrometer (Appendix S3). To obtain a homogeneous preparation for biochemical studies, VRK was subsequently co-expressed with λ-phosphatase prior to purification. SDS-PAGE analysis showed a predominant band corresponding to the expected molecular weight (Figure 2), and mass spectrometry confirmed the protein was unphosphorylated. Recombinant human VRK1 was purified as detailed in the Methods section alongside the Wb-VRK enzyme for comparative analyses. All constructs produced soluble, catalytically active protein and the *W. bancrofti* VRK (residues 1-339) construct was used for all subsequent biochemical assays.

**Fig 2.**
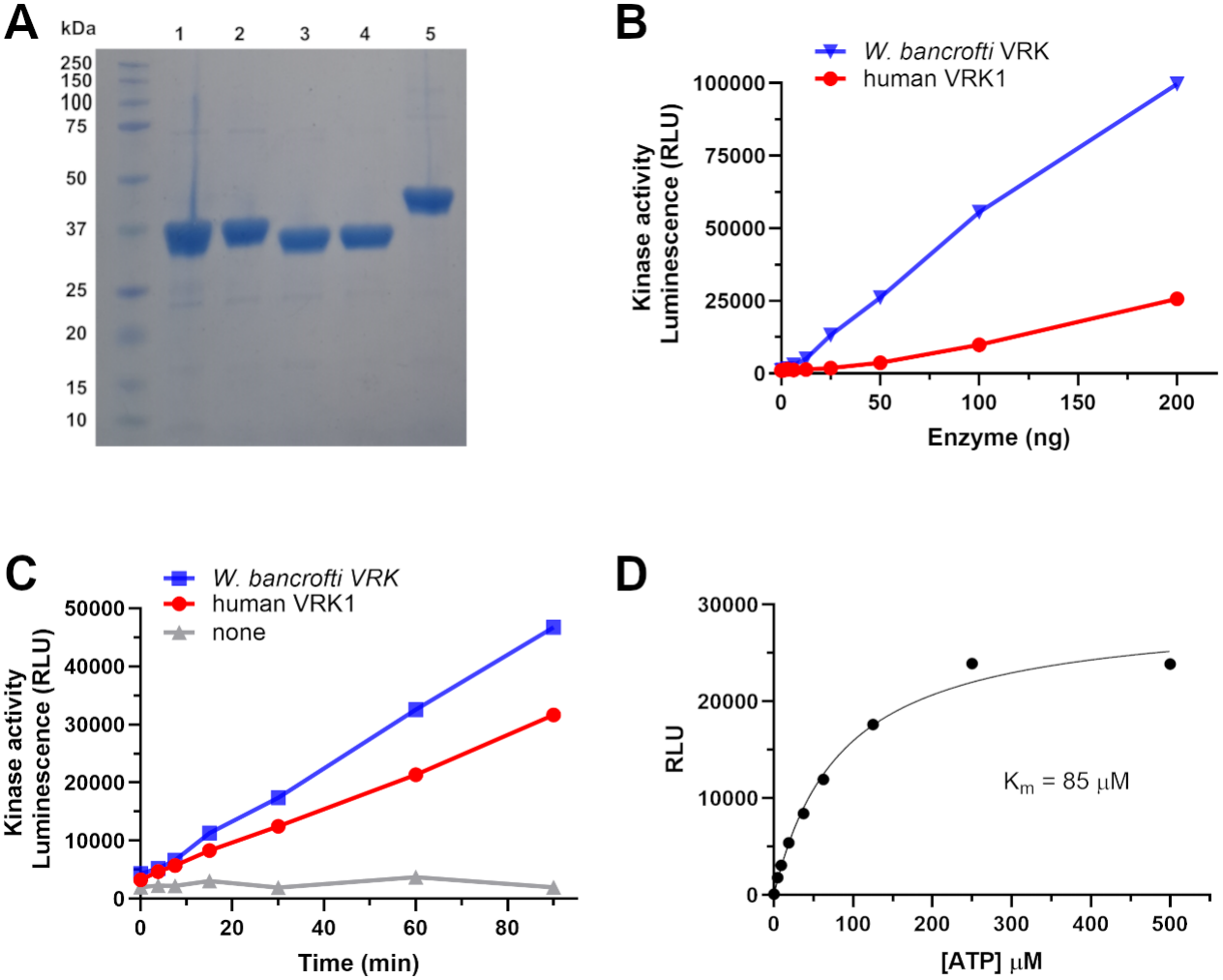
*W. bancrofti* VRK catalytic activity. (A) SDS–PAGE analysis of purified recombinant Wb-VRK following nickel-affinity purification and size-exclusion chromatography. Lanes 1 & 2, *W. bancrofti* VRK aa1-339; Lanes 3 & 4, *W. bancrofti VRK* aa 12-331; Lane 5, human VRK1. In 2, 4 and 5, kinase was co-expressed with lambda phosphatase. The protein migrated at the expected molecular weight. (B) Enzyme concentration-response showing Wb-VRK and human VRK1 activity across the indicated enzyme concentrations. (C) Time-course of Wb-VRK kinase activity under the assay conditions used for biochemical characterisation. (D) ATP saturation curve used to determine the apparent Michaelis constant (K_m_) for ATP. Data were fitted using the Michaelis–Menten equation in GraphPad.

Purified recombinant VRK displayed ATP-dependent kinase activity, confirming that the enzyme was catalytically competent (Figure 2). Enzyme activity increased proportionally over the concentration range examined, and time-course experiments showed a linear increase in product formation over the selected incubation period, indicating activity was within the initial velocity phase of the reaction (Figure 2B, C). The apparent K_m_ for ATP was 85 µM for Wb-VRK, compared with 52 µM for human VRK1 under the same assay conditions, indicating broadly similar ATP dependence between the two enzymes (Figure 2D, Appendix S4). Under the optimised assay conditions, the assay demonstrated a Z’ factor of 0.5, indicating good assay robustness and suitability for compound screening (Appendix S5).

Together, these data demonstrate that recombinant Wb-VRK is catalytically active and that the optimized biochemical assay is suitable for evaluating small-molecule inhibitors.

### 3.3 Screening identifies the first inhibitors of *W. bancrofti* VRK

Having established a robust recombinant enzyme preparation and biochemical assay, we next sought to identify the first small-molecule inhibitors of Wb-VRK. As an initial screening strategy, 27 molecules from the opnMe kinase-focused compound collection were evaluated using differential scanning fluorimetry (DSF), with compounds producing positive thermal shifts (ΔT_m_) greater than 2.5 °C relative to the DMSO control considered primary hits (Figure 3A). Three compounds (BI-4732, BI-605906 and BI-8128) satisfied this criterion and were prioritised for further investigation.

**Fig 3.**
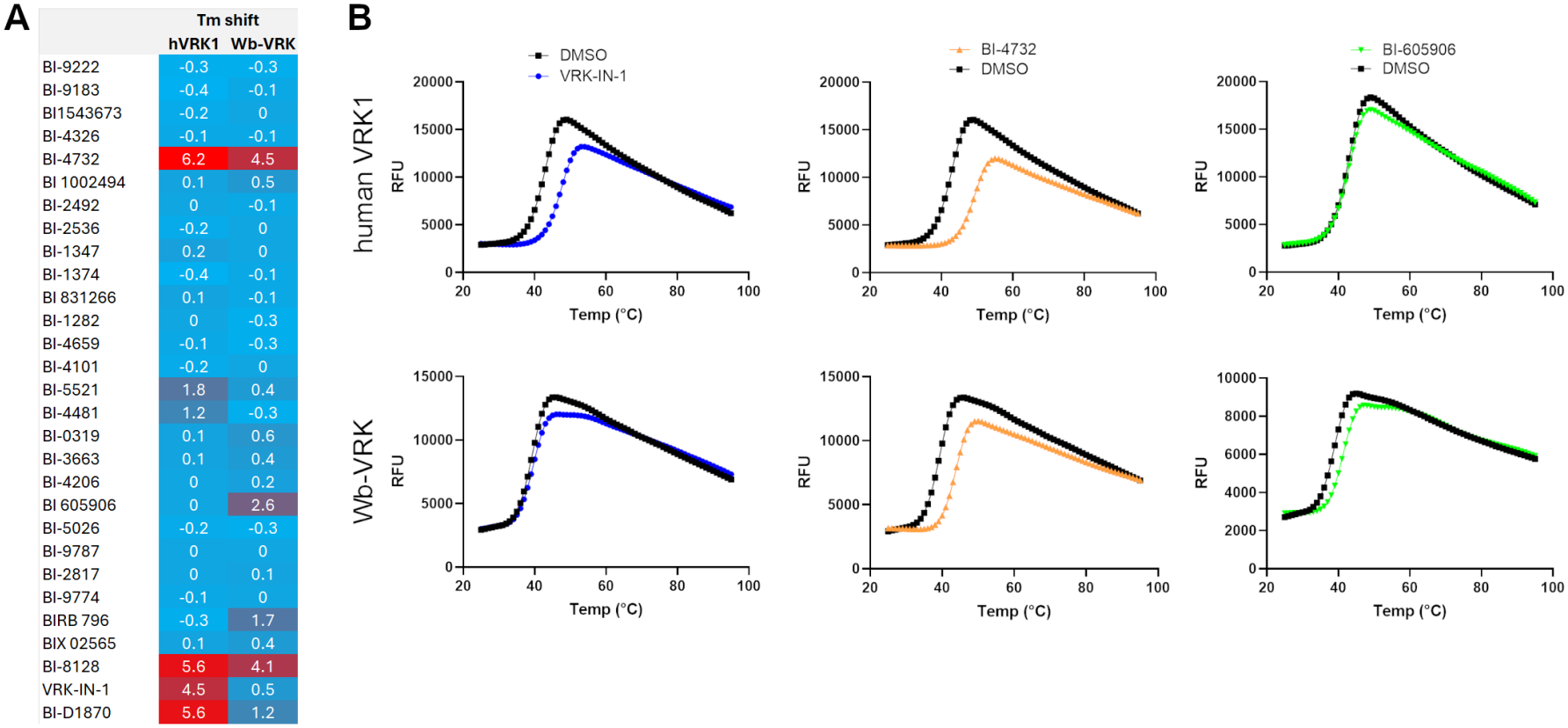
Identification of Wb-VRK ligands by differential scanning fluorimetry (DSF). (A) Thermal shifts (ΔTm) of *W. bancrofti* and human VRK1 following screening of the opnMe kinase compound collection. Data are coloured as a heat map from −0.3 °C (blue) to 6.2 °C (red), and compounds producing a ΔTm >2.5 °C were considered primary hits. (B) Representative DSF melting curves for human VRK1 in the presence of DMSO, a known human VRK1 inhibitor and selected compounds identified during screening.

In parallel, the same compounds were evaluated against recombinant human VRK1 to assess relative binding selectivity. Human VRK1 reference inhibitors[27], VRK-IN-1 and BI-D1870, were included as positive controls (Figure 3B, C) and produced ΔT_m_ shifts of 4.5 and 5.6 °C respectively, with only small effects on Wb-VRK. While the compounds BI-4732 and BI-8128 stabilised both proteins, the compound BI-605906 produced a larger thermal shift for Wb-VRK than for human VRK1, indicating preferential binding for the Wb-VRK enzyme. In contrast, BI-5026, a structurally related inactive analogue of BI-605906, did not produce a significant thermal shift for either protein, supporting the specificity of the observed ligand-induced stabilisation.

Because ligand binding detected by DSF does not necessarily predict enzyme inhibition, compounds producing significant thermal stabilisation were subsequently evaluated using the Wb-VRK kinase assay to determine their inhibitory activity.

### 3.4 Kinase assay validation of DSF hits identifies inhibitors of Wb-VRK

To determine whether hits identified by DSF translated into functional inhibition, the hit compounds were evaluated using the optimised Wb-VRK kinase assay. All three compounds identified in the primary DSF screen inhibited Wb-VRK activity in a concentration-dependent manner, although with differing potencies (Figure 4). Concentration-response curves were generated and fitted using a four-parameter logistic model to determine IC_50_ values.

**Fig 4.**
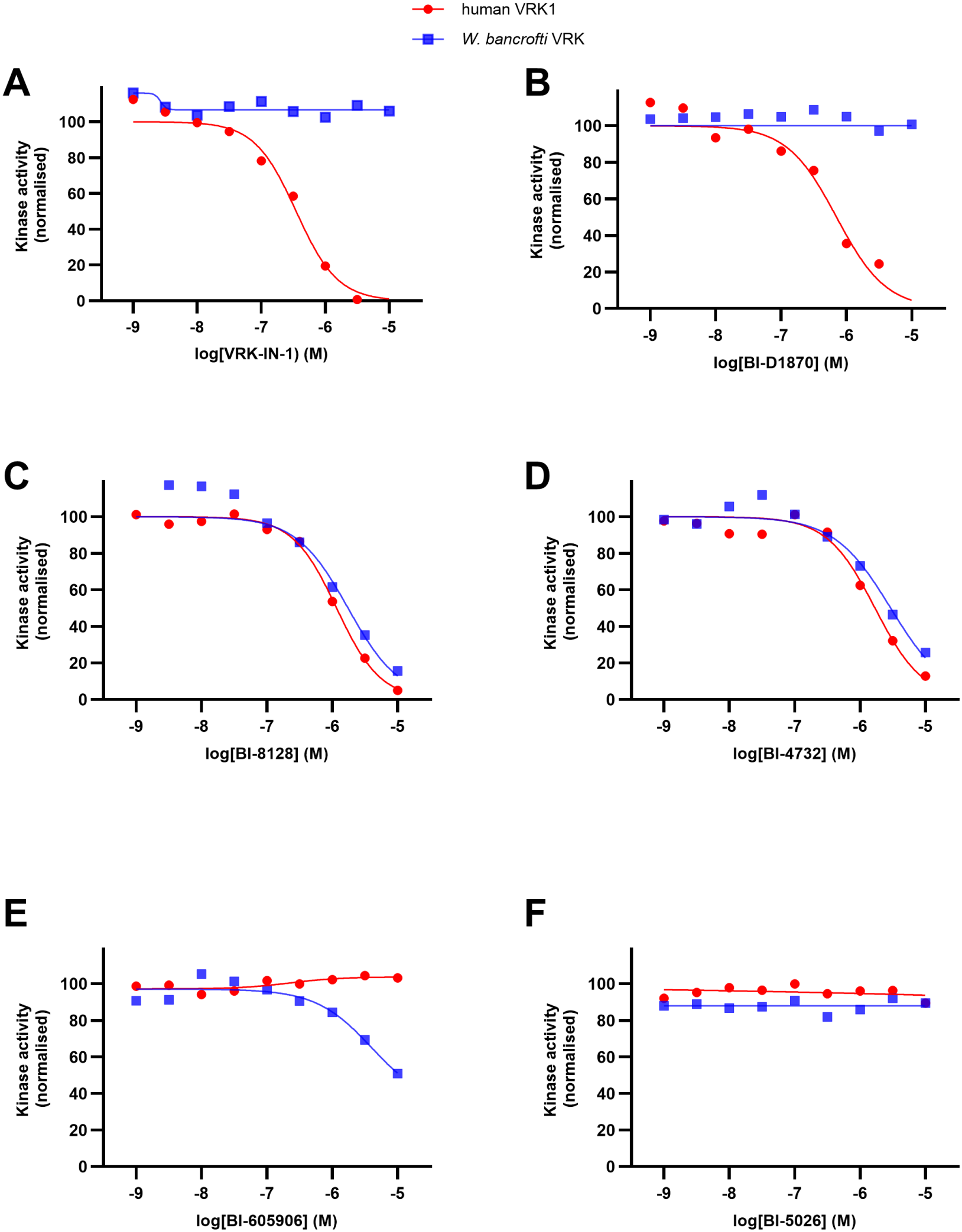
Concentration-dependent inhibition of Wb-VRK and human VRK1 by compounds identified through DSF screening. (A–E) Concentration-response curves for inhibition of recombinant Wb-VRK and human VRK1 by the indicated compounds. (F) Concentration-response analysis of the inactive structural analogue BI-5026, which showed no measurable inhibition of VRK activity over the concentration range tested. Kinase activity was measured using the optimized biochemical assay described in Figure 2 following incubation with increasing concentrations of each compound. Data were fitted using a four-parameter logistic model to determine IC_50_ values. Data are presented as the mean from two independent experiments, each performed in duplicate.

BI-8128 and BI-4732 produced a clear concentration-dependent reduction in Wb-VRK kinase activity with IC_50_ values of 1.6 and 1.8 µM respectively (Figure 4). In contrast, BI-605906 exhibited weaker inhibitory activity, which was incomplete over the concentration range tested, and gave an estimated IC_50_ values of 4 µM.

Consistent with the DSF analysis, the inactive structural analogue BI-5026 showed little or no inhibition of Wb-VRK across the concentration range tested, supporting the specificity of BI-605906-mediated inhibition.

Comparative analysis with human VRK1 demonstrated that BI-605906 retained preferential activity towards the Wb-VRK enzyme, consistent with the observed DSF ΔT_m_ assay data. Both BI-8128 and BI-4732 inhibited human VRK1 with similar potency to that observed with the Wb-VRK kinase, which again agrees with DSF ΔT_m_ assay data.

The known human VRK1 inhibitors (VRK-IN-1 & BI-D1870) inhibited human VRK1 kinase activity with IC_50_ values of 0.46 and 3.1 µM respectively and showed little or no inhibition of Wb-VRK.

### 3.5 ATP competition indicates ATP-competitive inhibition of Wb-VRK

To investigate the mechanism of inhibition, the effects of ATP concentration on inhibitor potency were examined. The inhibitory potency of BI-605906 decreased with increasing ATP concentration, consistent with competition for the ATP-binding site (Figure 5). Similar ATP-dependent trends were observed for BI-8128 and BI-4732, although reversal of inhibition was less pronounced under the conditions tested (Appendix S6).

**Fig 5.**
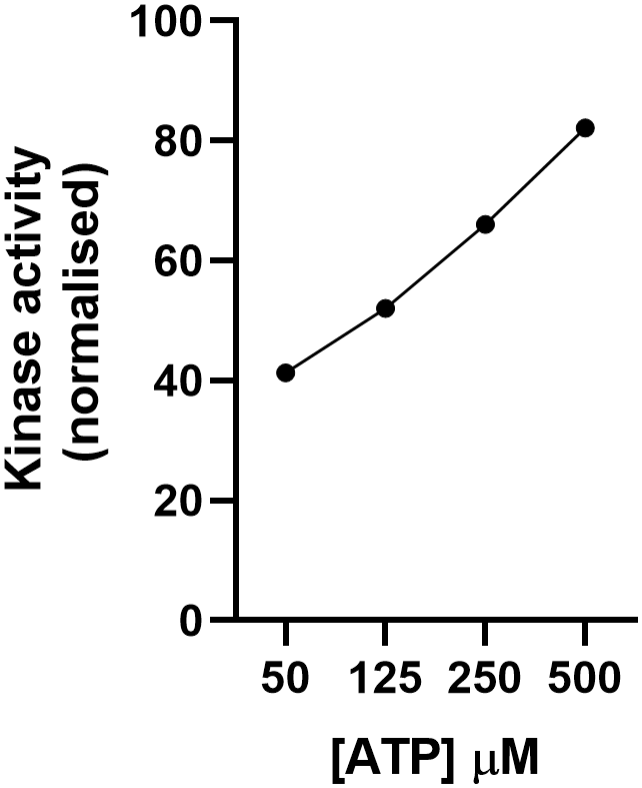
ATP competition analysis of BI-605906 inhibitory action. Wb-VRK activity was measured in the presence of a fixed concentration of BI-605906 (10 μM) and increasing concentrations of ATP. Inhibition decreased with increasing ATP concentration, consistent with ATP-competitive inhibition. Data are presented as the mean from two independent experiments performed in triplicate.

### 3.6 Molecular docking provides a structural rationale for inhibitor binding and selectivity

Molecular docking predicted that BI-605906 occupies the ATP-binding cleft of Wb-VRK (Figure 6A), where it is stabilised by two hydrogen-bond interactions with hinge backbone Tyr126 and Glu127 together with a π–π interaction involving Phe35 and multiple hydrophobic contacts within the binding pocket (Figure 6B, C). Replacement of the primary amide of BI-605906 with the tertiary dimethylamide as found in BI-5026 is likely to lead to loss or weakening of these interactions and could explain its lack of detectable binding and inhibitory activity.

**Fig 6.**
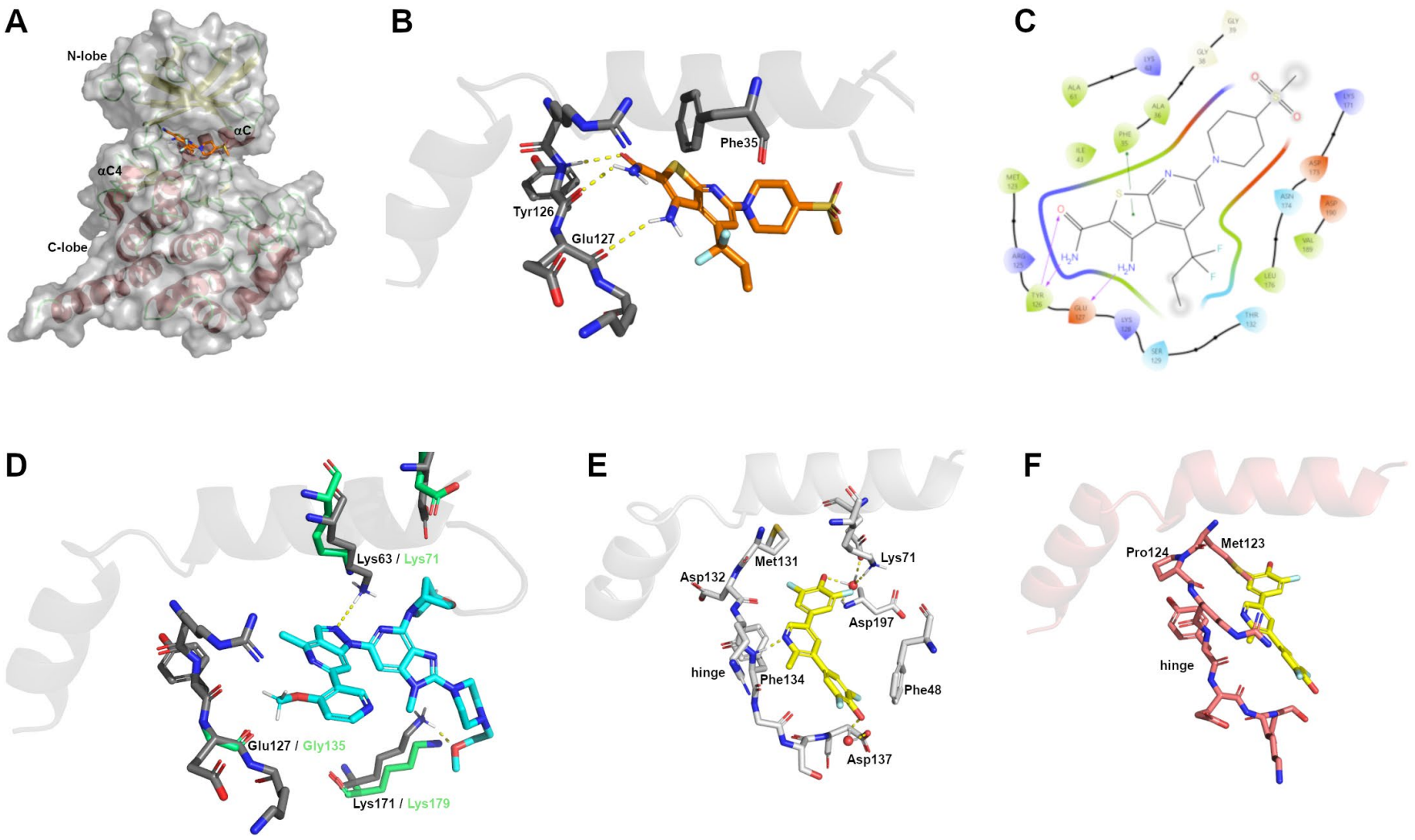
Docking of inhibitors to VRK. (A) Surface representation of the *W. bancrofti* VRK kinase domain (AF-J9FK31-F1-model_v4) with BI-605906 occupying the predicted ATP-binding pocket. (B) Detailed view of the predicted BI-605906 binding mode in Wb-VRK, showing key interactions between the inhibitor and binding-site residues. (C) Two-dimensional interaction map of BI-605906 with Wb-VRK. (D) Comparison of the predicted BI-8128 binding mode in Wb-VRK and human VRK1 (pdb: 6VXU). Wb-VRK residues are shown in grey and corresponding residues from human VRK1 in green. The conserved interactions with the ATP-binding pocket are consistent with the experimentally observed activity of BI-8128 against both orthologues. (E) Predicted binding of VRK-IN-1 to human VRK1. (F) Differences in the hinge sequence of Wb-VRK, specifically Met123, are predicted to alter the pocket shape which would be expected to prevent VRK-IN-1 inhibitor binding.

A proposed structural basis for the preferential binding of BI-605906 to Wb-VRK is provided by differences within the ATP-binding pocket (Appendix S7). Relative to Wb-VRK, human VRK1 contains Asp137 in place of Ser129 at the C-terminal end of the hinge region, which is predicted to alter the local environment surrounding the ligand’s difluoropropyl substituent. Together with a distinct conformation of the P-loop phenylalanine residue, these differences may reduce favourable binding interactions in human VRK1, although the dynamic nature of this region precludes firm conclusions from docking alone.

Docking of BI-8128 predicted a conserved ATP-competitive binding mode in both Wb-VRK and human VRK1 (Figure 6D, Appendix S8). BI-4732 belongs to the same chemical series with a four heterocycle core scaffold and differs only in peripheral substituents. Consistent with this close structural similarity, docking predicted a similar binding orientation and interaction profile. Superimposition of Wb-VRK and human VRK1 (PDB: 6VXU) revealed that the residues predicted to form hydrogen-bonding interactions with BI-8128 are conserved between the two proteins, providing a structural rationale for the dual inhibitory activity of this compound (Figures 6D).

VRK-IN-1 and BI-D1870 lacked detectable inhibitory activity against Wb-VRK and were, at best, weak binders in the thermal shift assay. In contrast, both molecules inhibited human VRK1 and showed clear evidence of binding. Docking suggests a structural basis for this preferential interaction with human VRK1 arising from differences within the ATP-binding pocket (Figure 6E, F and Appendix S9).

In human VRK1, VRK-IN-1 adopts a binding mode in which the inhibitor forms hydrogen-bonding interactions with the backbone of hinge residue Phe134, while hydroxyl groups of the phenolic rings at either end of the molecule form water-mediated interactions with Asp137, Asp197, Lys71 and Glu83. The aromatic core of the molecule is further stabilised by hydrophobic packing.

In Wb-VRK (Figure 6F), the start of the hinge region adopts a different conformation. In particular, Met123 occupies a position that would sterically conflict with VRK-IN-1 when the inhibitor is placed in the human VRK1 binding pose. This altered pocket shape would be expected to prevent the inhibitor from adopting the binding mode observed in human VRK1, providing a rationale for its preferential binding.

### 3.7 Phenotypic evaluation of compounds against *Brugia malayi* microfilariae

A complete reduction in *Brugia malayi* microfilariae motility was observed with the compounds BI-4732 and BI-8128 in the mid-to-high micromolar range, while BI-605906 demonstrated comparatively weaker activity, producing approximately 75% inhibition only at the highest concentration tested (50 μM) (Figure 7). The compounds BI-4732 and BI-8128 produced significant effects after 48 hours treatment with the highest concentration. Notably, the compounds demonstrating greater activity in the VRK biochemical assays also generally exhibited stronger phenotypic effects against *B. malayi* microfilariae, suggesting a degree of correspondence between biochemical and phenotypic activity.

**Fig 7.**
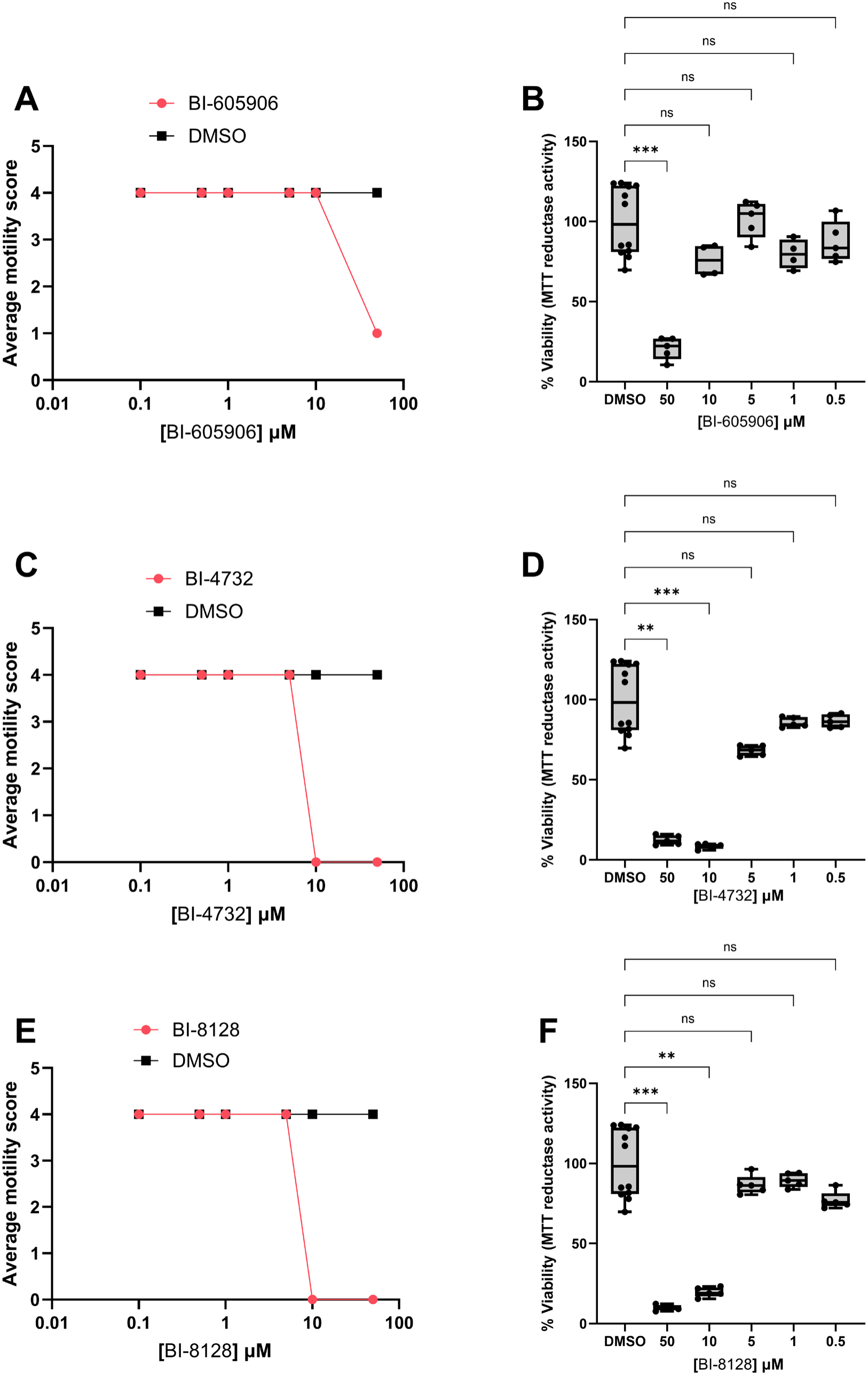
Phenotypic evaluation of compounds against *Brugia malayi* microfilariae. Effects of compound treatment on *B. malayi* microfilarial motility, assessed on day 9 following exposure to the indicated concentrations of each compound (A, BI-605906; C, BI-4732, E, BI-8128) with 8,000 microfilariae per well using five replicate wells ± SEM for an independent experiment. (B, BI-605906; D, BI-4732, F, BI-8128) Metabolic activity of *B. malayi* microfilariae following 9 days of compound treatment, determined using the MTT assay. Data are presented as box-and-whisker plots, with the median indicated within each box, interquartile range (25th–75th percentiles), whiskers representing minimum-maximum, and individual data points representing the five technical replicate wells. Data are from one independent experiment. Statistical significance was determined using the Kruskal–Wallis test followed by Dunn’s multiple comparisons test. P-values are indicated as follows: p < 0.01 (**), p < 0.001 (***).

Assessment of metabolic activity (Figure 7), a measure of parasite viability, using the MTT assay following 9 days of treatment revealed a similar pattern of compound activity to that observed in the motility assays. Compounds BI-605906, BI-4732 and BI-8128 (50 μM) significantly reduced *B. malayi* microfilariae MTT reductase activity by 75%, 88% and 91% respectively. The findings provide complementary evidence that the observed effects on microfilarial motility are accompanied by changes in metabolic activity.

## 4. Discussion

To the best of our knowledge this study provides the first biochemical characterisation of *W. bancrofti* Vaccinia-Related Kinase (VRK), a promising target for development of antiparasitic agents for lymphatic filariasis and establishes a robust recombinant assay suitable for inhibitor discovery. Using a combination of differential scanning fluorimetry, biochemical inhibition assays, *B. malayi* phenotypic assays and molecular docking, we identified the first small-molecule inhibitors of Wb-VRK and provide initial evidence of their antiparasitic activity, highlighting their promise as starting points for future inhibitor development.

*W. bancrofti* Vaccinia-Related Kinase (VRK) possesses several characteristics that make it an attractive antiparasitic drug target. Kinases are well-established as druggable targets [10] and comparative genomic analyses of the orthologous gene in *Caenorhabditis elegans* supports an essential biological role for the enzyme, with RNAi-mediated depletion resulting in embryonic lethality, severe developmental defects, reduced growth, sterility and shortened lifespan. Expression of the *C. elegans* orthologue *VRK1* throughout embryonic, larval and adult stages is consistent with a fundamental role in nematode development and survival. Publicly available *B. malayi* RNA-seq data shows that the VRK orthologue Bm3664 is expressed across the life cycle, including in adult females, with relatively higher expression in germline tissue and early larval stages [15]. Although *C. elegans* data indicate VRK is functionally important for multiple processes and is a biological vulnerability, whether these VRK functions are conserved between the free-living nematode *C. elegans* and parasitic nematodes such as *W. bancrofti* remains unclear. Although the catalytic domain is conserved, the kinase domain of *W. bancrofti* VRK shares less than 35% sequence identity with human VRK1, suggesting sufficient divergence to permit the development of parasite-selective inhibitors. This hypothesis is supported by our findings with BI-605906 which displayed some selectivity over human VRK1 in biochemical assays.

Development of a robust biochemical assay represents an important enabling technology for Wb-VRK kinase drug discovery. The assay demonstrated reproducible ATP-dependent activity, appropriate kinetic behaviour and a favourable Z’ factor, providing confidence that it can support future screening. The apparent ATP K_m_ of Wb-VRK was comparable to that of human VRK1 measured under the same assay conditions, suggesting that any observed differences in inhibitor potency are unlikely to arise from major differences in ATP affinity.

Screening of the opnMe kinase collection identified three compounds capable of binding Wb-VRK, with biochemical validation confirming concentration-dependent inhibition. The structurally-related compounds BI-8128 and BI-4732 inhibited Wb-VRK with similar potency to human VRK1. Particularly notable was BI-605906, which displayed preferential binding and inhibition of Wb-VRK relative to human VRK1, whereas the structurally related inactive analogue BI-5026 failed to produce thermal stabilisation or enzyme inhibition. Together these findings support a specific interaction between BI-605906 and the Wb-VRK kinase. Inhibition by all three compounds was ATP-competitive, consistent with competition for the ATP-binding site.

In contrast with BI-605906, the previously reported human VRK1 inhibitors VRK-IN-1 and BI-D1870 produced little or no inhibition of Wb-VRK under the assay conditions used (Figure 4D). These findings indicate that inhibitors developed against human VRK1 are not necessarily active against the parasite orthologue, despite conservation of the catalytic kinase domain.

All three compounds (BI-8128, BI-4732 and BI-605906) with Wb-VRK inhibitory activity in biochemical assays were also active against *B. malayi* microfilariae in both the motility and MTT assay, a measure of metabolic activity, which is a proxy for viability. The potency in the phenotypic assay tracks biochemical activity, suggesting that the phenotypic effect is at least in part “on-target”, since a purely non-specific toxic effect would not be expected to correspond to enzyme inhibition.

Molecular docking into Wb-VRK and human VRK1 provided a structural rationale for the observed biochemical findings by predicting occupation of the ATP-binding cleft and interactions with catalytic site residues. Sequence alignment of the Wb-VRK and *B. malayi* VRK kinase domains showed the key catalytic motifs, including the ATP-binding glycine-rich loop, hinge and DFG motif are fully conserved. Although these predictions require experimental confirmation, they suggest that subtle differences within the ATP-binding pocket may contribute to the preferential activity of BI-605906 observed against Wb-VRK.

Several limitations of the study should be acknowledged. While biochemical potency of the three compounds against Wb-VRK tracks effects in the *B. malayi* phenotypic assay the data are suggestive, not proof of on-target *B. malayi* VRK activity. BI-605906 is a potent and selective mammalian IKKβ inhibitor, and its selectivity has been assessed against a large kinase panel, with only three significant off-target hits identified. BI-8128 and BI-4732 are epidermal growth factor (EGFR) kinase inhibitors that show mutant-selective inhibition. Profiling of BI-4732 across a broad kinase panel shows limited off-target kinase activity, including VRK2. In light of this, and the unknown selectivity profile of these compounds against the parasite kinome, the phenotypic effects may be due to interaction with VRK or other kinases.

This study focused on *B. malayi* microfilariae, which are readily obtained in sufficient numbers for medium-throughput screening and allowed us to test the activity of the compounds in a whole-organism context. Adult worms are the clinically relevant target for macrofilaricidal drug development, and the activity of these compounds against adult stages was not assessed here. Our findings should therefore be interpreted as an initial demonstration that Wb-VRK inhibitors can exert anthelmintic effects on filarial parasites, rather than as evidence of macrofilaricidal efficacy. Evaluation of adult-stage activity is beyond the scope of the present study and will be addressed in future work.

Molecular docking predictions were based on an AlphaFold2-predicted structure, owing to the absence of an experimentally determined Wb-VRK structure, and the rigid-receptor approach does not account for the dynamic factors that are likely to govern binding. The docking results should therefore be regarded as hypothesis-generating rather than as definitive models of binding.

The compounds identified here are best viewed as starting points rather than optimised leads, and improving their potency and selectivity over human kinases will require further screening and medicinal chemistry. The parallels between biochemical inhibition of Wb-VRK and activity against *B. malayi* microfilariae are consistent with VRK contributing to the anthelmintic effect, although, as noted above, it does not establish that VRK is the relevant target.

In conclusion, this work provides a validated biochemical assay for *W. bancrofti* VRK and identifies chemical scaffolds that inhibit the enzyme and show activity against filarial microfilariae. These findings provide a basis for further investigation of VRK as a potential anthelmintic target and for the development of more selective inhibitors.

## Acknowledgements

We gratefully acknowledge Boehringer Ingelheim for providing test compounds via its open innovation platform opnMe. The authors acknowledge Dr Lina El Badaoui and Safoora Arkian for experimental assistance and Dr Jon Elkins for helpful discussions.

## CRediT authorship contribution statement

AOS: Conceptualization, Funding Acquisition, Investigation, Writing – Review & Editing

MRP: Investigation, Writing – Original Draft Preparation, Writing – Review & Editing

FP: Funding Acquisition, Writing – Review & Editing

SH: Methodology, Investigation, Visualization, Writing – Review & Editing

JT: Funding Acquisition, Investigation, Methodology, Project Administration, Supervision, Visualization, Writing – Review & Editing

AJB: Conceptualization, Formal Analysis, Funding Acquisition, Investigation, Methodology, Project Administration, Supervision, Visualization, Writing – Original Draft Preparation, Writing – Review & Editing

## AI Declaration

AI tools were used only to support text editing. The conceptual diagram Figure 1A was generated using Google’s Gemini 3.1 Pro and Nano Banana 2 model. The output was verified by reference to published literature.

